# Inter-individual variation in gut microbiome obscures tumor-associated signal in colorectal cancer

**DOI:** 10.64898/2026.12.08.772434

**Authors:** Alexander Le Bartholomew, Shibu Yooseph

## Abstract

Colorectal cancer (CRC) is a leading cause of cancer-related deaths worldwide. There is growing evidence linking CRC to the gut microbiome. We present here a novel analysis of a previously published CRC gut microbiome study (NCBI Bioproject PRJNA743150). The 16S ribosomal RNA (rRNA) sequence dataset in this study was generated from biopsy samples collected from a cohort of 51 patients, 50 of whom contributed both a normal and a tumor tissue sample. Here, we were interested in whether we could predict tumor vs. normal states and also if we could predict CRC recurrence. Analysis of the 16S rRNA-based taxonomic profiles (after centered log-ratio transformation) revealed that paired normal and tumor profiles from the same individual had significantly higher cosine similarity (the dot product of L2-normalized profiles) compared to randomized pairings of normal and tumor profiles (0.72 vs. 0.46, *p <* 0.0001). This implies that microbiome samples group more closely based on *source individual* than *tissue type*. We then examined this inter-individual signal further by training random forest classifiers (RFC) to distinguish tumor from normal tissue on cross validated data grouped by patient such that patients normal and tumor sample was never split between the training and test sets. An RFC trained on individual sample profiles reached an area under the ROC curve (AUC) of 0.75, whereas an RFC trained on the within-patient difference between each patient’s tumor and normal profile reached an AUC of 0.91. Ordination of the within-patient differences showed a dominant shared axis of tumor-associated change that is not visible when samples are pooled. In contrast, neither design predicted CRC recurrence above chance. Our analysis shows that accounting for inter-individual variation increases prediction accuracy when distinguishing between normal and tumor states.

## Introduction

Colorectal cancer (CRC) is a leading cause of cancer related deaths worldwide [1]. It is a complex disease which is attributed in a majority of cases to nongenetic or epigenetic factors, and about 20% of cases are attributed to genetic factors [2]. Some factors like obesity [3], processed meat [4], and smoking [5] have been found to increase the odds of developing CRC. Differences in gut microbiome composition have also been noted between healthy individuals and those with CRC [6, 7]. Bacterial species such as *Fusobacterium nucleatum* and *Bacteroides fragilis* have been repeatedly implicated as potentially oncogenic based on their enrichment in tumor tissue [7–10]. However, the entangling of the various factors makes it difficult to distinguish between the causes and effects of CRC.

The convention of pooling samples across patients and comparing normal vs. tumor tissue as categorical groups makes an implicit assumption—that the inter-condition difference is larger and more informative than the inter-individual difference. This assumption is rarely tested directly. Gut microbiome composition is shaped by various factors including diet, host genetics, geography, antibiotic history, and other environmental exposures [11]. When normal and tumor samples are aggregated across individuals without accounting for this baseline, inter-individual variation may obscure or confound the tumor-associated signal rather than reflect true disease biology [12]. A study design, in which each patient’s tumor microbiome is interpreted relative to their own normal tissue associated microbiome, may therefore be better positioned to isolate the true effect of tumor development on microbial composition. Despite this, many CRC microbiome studies rarely leverage this paired sample design or explicitly test whether individual-level signatures contribute more variance than tissue-type differences [7]. This gap in the literature motivates the present study, which directly compares the strength of the inter-individual signal against the intra-individual normal vs. tumor signal, and measures what is gained when tumor microbiome profile is referenced against the normal tissue microbiome profile.

This paper presents a novel analysis of data from a previously published microbiome study [13] to address the points raised above. This study included a cohort of 51 CRC patients, 50 of which had two biopsy samples (one tumor and one normal) obtained from each patient. Each patient was also labeled as recurrent or non-recurrent for CRC.

The analysis here differs from that presented in the original study in several respects. 16S rRNA data was processed to identify amplicon sequence variants (ASVs) (as opposed to the operational taxonomic units (OTUs) based approach in the original study) [14]. These ASV based taxonomic profiles were then analyzed to determine whether samples clustered by disease status or by individual patient, with the goal of finding out whether the tissue-type or the inter-individual signal strength was higher. We then examined the implications of this difference in signal strength by training random forest classifiers (RFC) [15] to separate tumor from normal tissue in two ways: one treating each biopsy as an independent sample, and one trained on the difference between the tumor and normal profiles of the same patient. All classifiers were evaluated with cross-validation that keeps both samples from a patient in the same fold, and assessed against permutation nulls that preserve the paired structure of the data. Finally, we applied the same two designs to predict CRC recurrence.

## Materials and methods

### Ethics statement

The study presented here is a secondary analysis of publicly available, de-identified 16S rRNA sequencing data deposited in NCBI (BioProject PRJNA743150) [13].

### Data acquisition

The 16S rRNA dataset (raw fastq files) was downloaded from NCBI (Bioproject PRJNA743150 [13])on September 10th 2025. Authors had no access to information that could identify individual patients. This CRC study consisted of a cohort of 51 patients. From each patient two biopsy samples were taken, one normal and one tumor. After download, 101 samples were available (51 normal and 50 tumor), giving 50 patients with a complete normal–tumor pair. Each patient was then also labeled as having recurrent or non-recurrent CRC; among the 50 paired patients, 17 were recurrent and 33 were non-recurrent.

### QIIME 2 data processing

The fastq files were processed using QIIME 2 [16] to identify ASVs. Subsequently, SILVA was used to assign taxonomic classification to ASVs. Sequences that were considered low quality, eukaryotic, unassigned, mitochondrial, or classified only as “uncultured” were filtered out of the data. ASV counts were then collapsed to the genus level. Genera present in fewer than 3 samples, or with a total count below 20 across all samples, were also excluded, leaving 134 genera across 101 samples. Following this these compositional data were CLR (Centered Log Ratio) transformed [17]. CLR transformed data was used for all downstream analysis.

### Ordination and dimensionality reduction

The data was then analyzed via Principal Component Analysis (PCA) in scikit-learn. A t-SNE analysis was also performed using scikit-learn with perplexity 30, PCA initialization, and 1,000 iterations.

### Permutation testing of sample similarity

A permutation test was conducted to see if the pairing between samples was significant. The null hypothesis was that there is no difference in similarity between normal vs. tumor samples when *paired by patient* or *randomly assigned*. Samples were treated as vectors in order to assess pairwise sample similarity using vector dot product (cosine similarity). Vectors were then paired by patient into normal and tumor categories. The similarity of the two was then computed for each patient. The mean similarity across all patients was then calculated. The larger the mean, the more similar the paired samples. Then for the permutation test the tumor sample vectors were randomly permuted across patients, so that each patient retained exactly one normal and one tumor vector. The same process of computing the similarity and taking the mean across patients was repeated on the now randomized normal vs. tumor pairs. Random shuffling followed by similarity calculation was repeated 10,000 times to estimate a *p*-value for likelihood that the originally seen paired behavior was due to chance.

### Random forest classification of tumor vs. normal tissue

All RFCs were built in scikit-learn with 500 trees, the square root of the number of features considered at each split, and a minimum of two samples per leaf. Because each patient contributed two biopsies, every cross-validation (CV) fold was grouped by patient, so that a patient’s normal and tumor samples were never split between the training and test sets. Without this constraint a classifier can score well by recognizing the patient rather than the tissue type, which—given the inter-individual signal reported below—would substantially inflate performance.

The *unpaired* RFC treated each of the 101 samples as an independent datapoint labeled normal or tumor, with class-balanced weights, and was evaluated using stratified, patient-grouped 5-fold CV.

The *paired* RFC was trained on within-patient differences. For each of the 50 paired patients, the difference vector

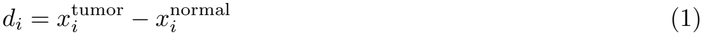

was computed on the CLR scale, where 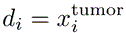 and 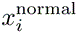 are the genus profiles of patient *i*. Because every patient yields exactly one difference vector, the tissue label is absorbed into the sign of *d_i_* and cannot be used directly as a classification target. We therefore gave each patient two rows: *d_i_*, labeled as the tumor-minus-normal direction, and *−d_i_*, labeled as the normal-minus-tumor direction. The classifier’s task is thus to recognize which direction of compositional change corresponds to tumor development, a balanced two-class problem with an expected accuracy of 50% under chance. Both rows from a patient were kept in the same fold using patient-grouped 5-fold CV, so that a model was never tested on the mirror image of a training row. Pair-level accuracy was defined as the fraction of patients for whom the model assigned a higher tumor-direction probability to *d_i_* than to *−d_i_*.

Feature importances were taken as the mean decrease in impurity from a model fit on all rows. Because impurity-based importance carries no sign, the direction of each taxon’s shift was summarized separately as the median of *d_i_* across patients, with a Wilcoxon signed-rank test of the null hypothesis that the within-patient shift is centered at zero. Wilcoxon tests were run for all 134 genera, and the resulting *p*-values were adjusted for multiple testing across all 134 tests with the Benjamini–Hochberg procedure. Correcting across every genus, rather than only the top-ranked ones, accounts for the fact that the top-ranked genera were selected by the classifier from the same data.

### Ordination of within-patient differences

To visualize the structure the paired classifier operates on, PCA and t-SNE were applied to the same *±d* matrix used for training, with points colored by direction label. t-SNE used the same settings as above. Note that this matrix is by construction symmetric about the origin: every row *d_i_* has a mirror *−d_i_*, so the overall centroid is exactly zero and the two class centroids are *d̄* and *−d̄*. Separation between the colors therefore reflects a consistent shared direction of change across patients rather than a difference in overall location.

### Permutation testing of classifier performance

Significance of each classifier was assessed by refitting it on permuted labels and comparing the observed AUC to the resulting null distribution. Permutations preserved the structure of the data. For the unpaired tumor vs. normal classifier, labels were swapped within each patient, which is equivalent to randomly choosing which of a patient’s two biopsies is called the tumor (200 permutations). For the paired classifier, the direction labels were likewise permuted within patient (200 permutations). For the recurrence classifiers, patient-level labels were shuffled across patients (1,000 permutations). *p*-values were computed as (*C* + 1)*/*(*N* + 1), where *C* is the number of permutations reaching at least the observed AUC and *N* is the number of permutations; with 200 permutations the smallest attainable value is 0.005.

### Recurrence classification

The same two designs were applied to recurrence. The unpaired recurrence RFC was trained on the 101 individual samples labeled by the source patient’s recurrence status, using stratified, patient-grouped 5-fold CV repeated over 20 random splits. The paired recurrence RFC was trained on the 50 within-patient difference vectors *d_i_*, one per patient, using stratified 5-fold CV repeated 20 times. Because each patient contributes a single row in this design, no grouping constraint is required.

## Code availability

All analysis code is available at https://github.com/bartholoalexander/CRC-Inter-Individual-Variation.

## Results

QIIME 2 processing yielded a mean sequence length of 375.04 base pairs and a mean frequency per sample of 36,187 features (S1 Table, S2 Table).

### Samples group by individual rather than tissue type

The PCA gave PC1 and PC2 of 11.7% and 8.4% variance respectively (Fig 1). Neither component separated samples by CRC recurrence status.

**Fig 1.**
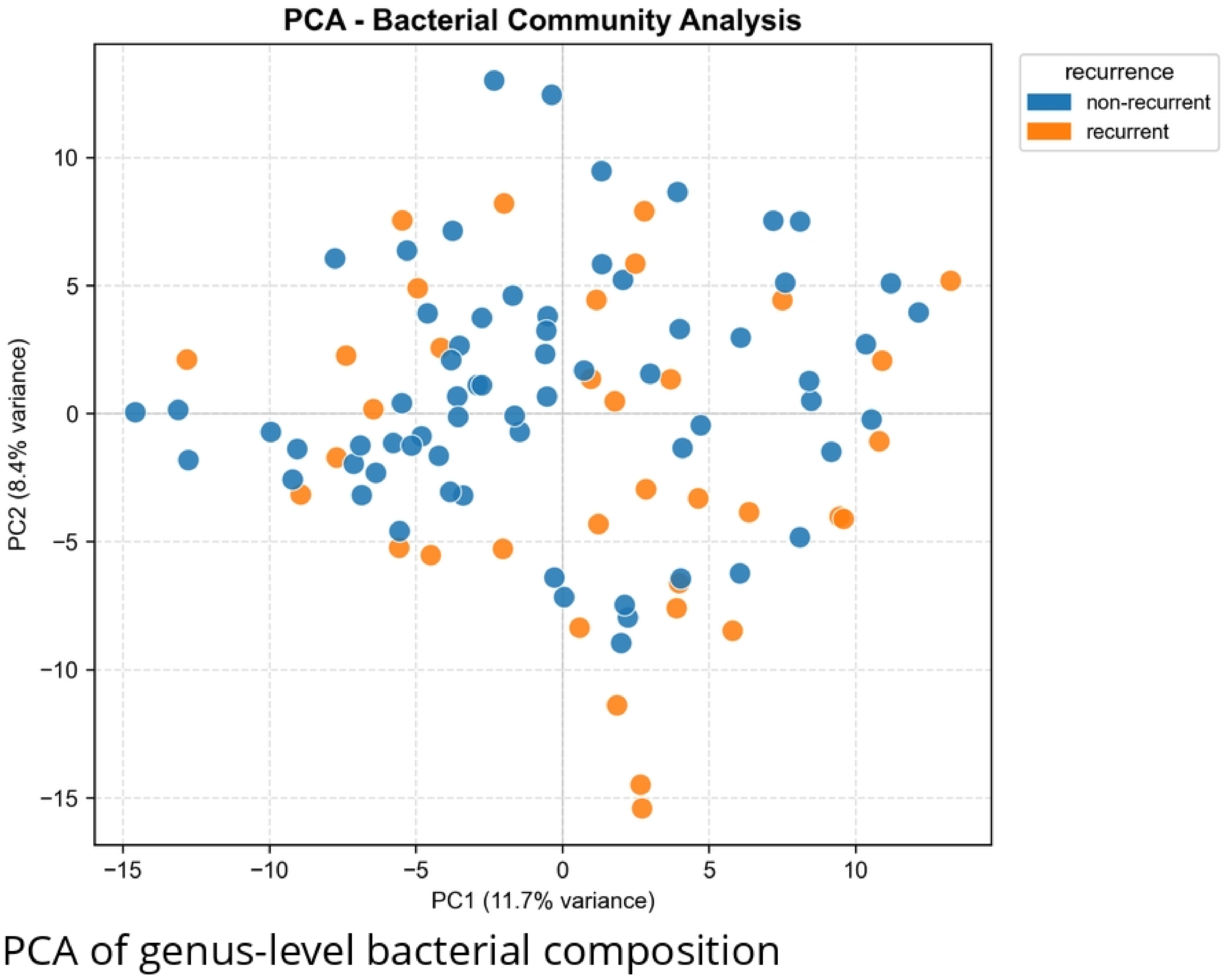
PCA of genus-level bacterial composition. PCA of CLR-transformed genus profiles for all 101 samples. Points are colored by non-recurrent (blue) and recurrent (orange) status.

The t-SNE showed no obvious pattern in recurrent vs. non-recurrent patients (Fig 2A). However, there was clear pairing behavior observed. This is shown in Fig 2B, where points are colored by patient.

**Fig 2.**
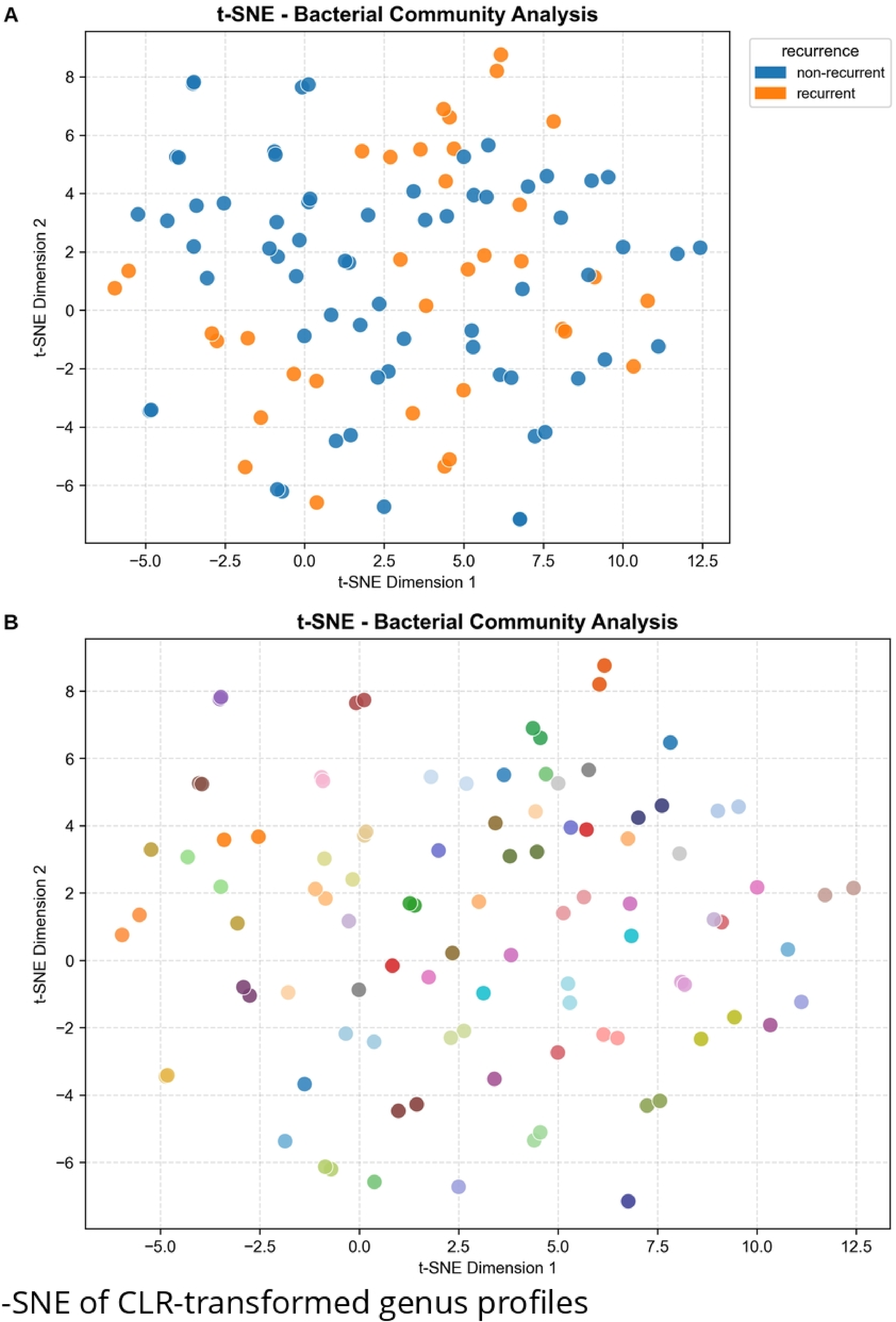
t-SNE of CLR-transformed genus profiles. A: Points colored by non-recurrent (blue) and recurrent (orange) status. B: The same embedding with points colored by patient; similar colors demonstrate pairing.

### Paired samples are more similar than randomized pairings

Permutation testing yielded an observed mean similarity of 0.720. In contrast, the mean of the shuffled mean similarities was found to be 0.463, with a maximum of 0.519. There was no other combination after 10,000 random shuffles that yielded as high a mean similarity as the experimentally observed one (Fig 3), giving *p <* 0.0001.

**Fig 3.**
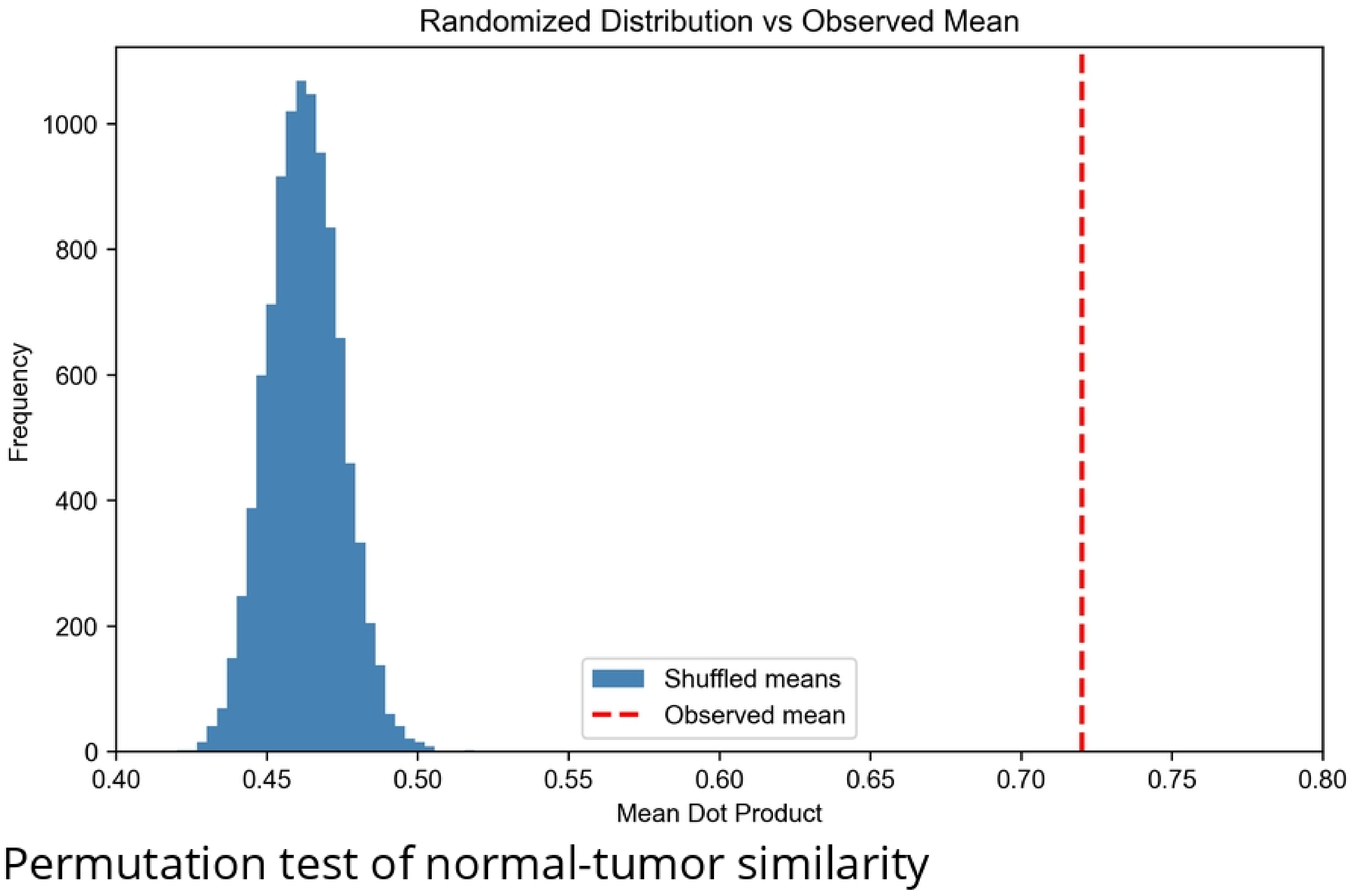
Permutation test of normal–tumor similarity. Distribution of the mean cosine similarity under 10,000 random reassignments of tumor profiles to patients (blue), against the observed mean for true patient pairs (red). The observed similarity is much higher than any shuffled value (*p <* 0.0001).

### Pairing substantially improves tumor vs. normal classification

Classification performance is summarized in Table 1. The unpaired RFC, which treated each biopsy as an independent sample, reached a pooled AUC of 0.75 and an overall accuracy of 69% across all 101 samples, with recall of 0.75 for normal tissue and 0.64 for tumor tissue. This was statistically significant and exceeded the AUC values from the permutation test (*p ≤* 0.005, Fig 4A).

**Fig 4.**
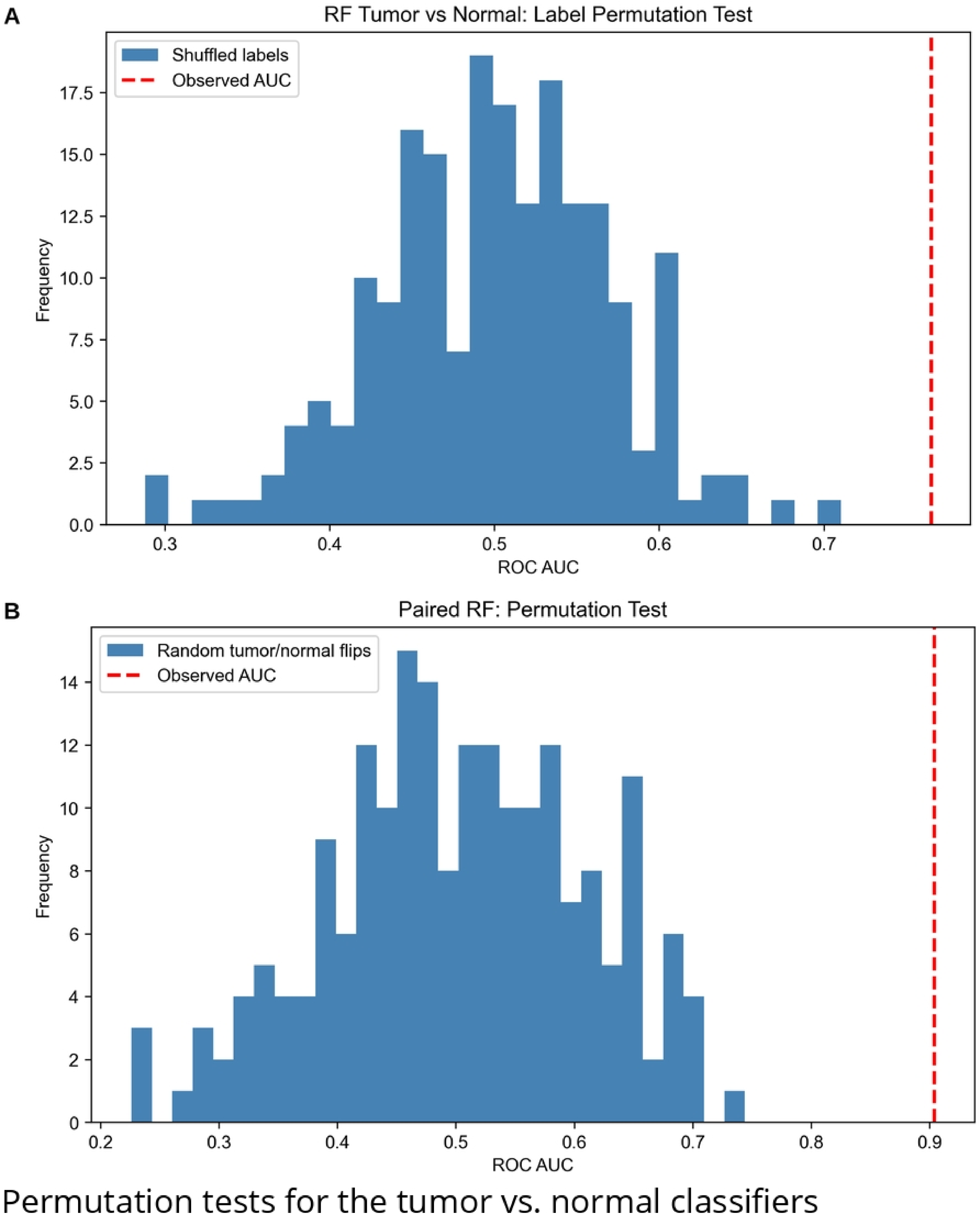
Permutation tests for the tumor vs. normal classifiers. Labels were shuffled within each patient. A: Unpaired RFC. B: Paired RFC. In both cases the observed AUC (red) falls outside the null distribution, and the null is centered at 0.5 as expected.

**Table 1.** Tumor vs. normal classifier performance under patient-grouped cross-validation.

|  | **Unpaired** | **Paired** |
|---|---|---|
| Unit of analysis | biopsy | patient difference |
| Rows | 101 | 100 (±*d*, 50 patients) |
| Pooled ROC AUC | 0.75 | 0.91 |
| Accuracy | 0.69 | 0.82<sup>a</sup> |
| Normal / tumor recall | 0.75 / 0.64 | — |
| Permutation AUC | 0.765 | 0.904 |
| Null mean AUC | 0.500 | 0.501 |
| *p* | ≤ 0.005 | ≤ 0.005 |

<sup>a</sup>Pair-level accuracy: the fraction of patients (41/50) for whom the true tumor-minus-normal direction received the higher tumor probability. Permutation AUC is the fold-mean statistic used by the permutation test and differs slightly from the pooled AUC. With 200 permutations the smallest attainable *p*-value is 0.005.

The paired RFC, trained on within-patient differences, performed considerably better, reaching a pooled AUC of 0.91. Its observed fold-mean AUC of 0.904 likewise exceeded every permutation value, against a null centered at 0.501 (*p ≤* 0.005, Fig 4B). Expressed per patient, the classifier assigned the higher tumor-direction probability to the true tumor-minus-normal difference for 41 of 50 patients (82%).

### Within-patient differences share a dominant axis of change

Ordination of the *±d* matrix makes the structure the paired classifier exploits directly visible (Fig 5). PCA on the differences gave a first component explaining 21.3% of variance, against 11.7% for PC1 of the pooled sample data, and the two direction labels separated along PC1 despite PCA being unsupervised (Fig 5A). Because the matrix is symmetric about the origin, this separation cannot reflect a difference in overall location; it indicates that the tumor-minus-normal differences share a consistent direction across patients, which PC1 recovers. The t-SNE of the same matrix showed the same separation, with the mirrored twins of each patient falling on opposite sides of the embedding (Fig 5B).

**Fig 5.**
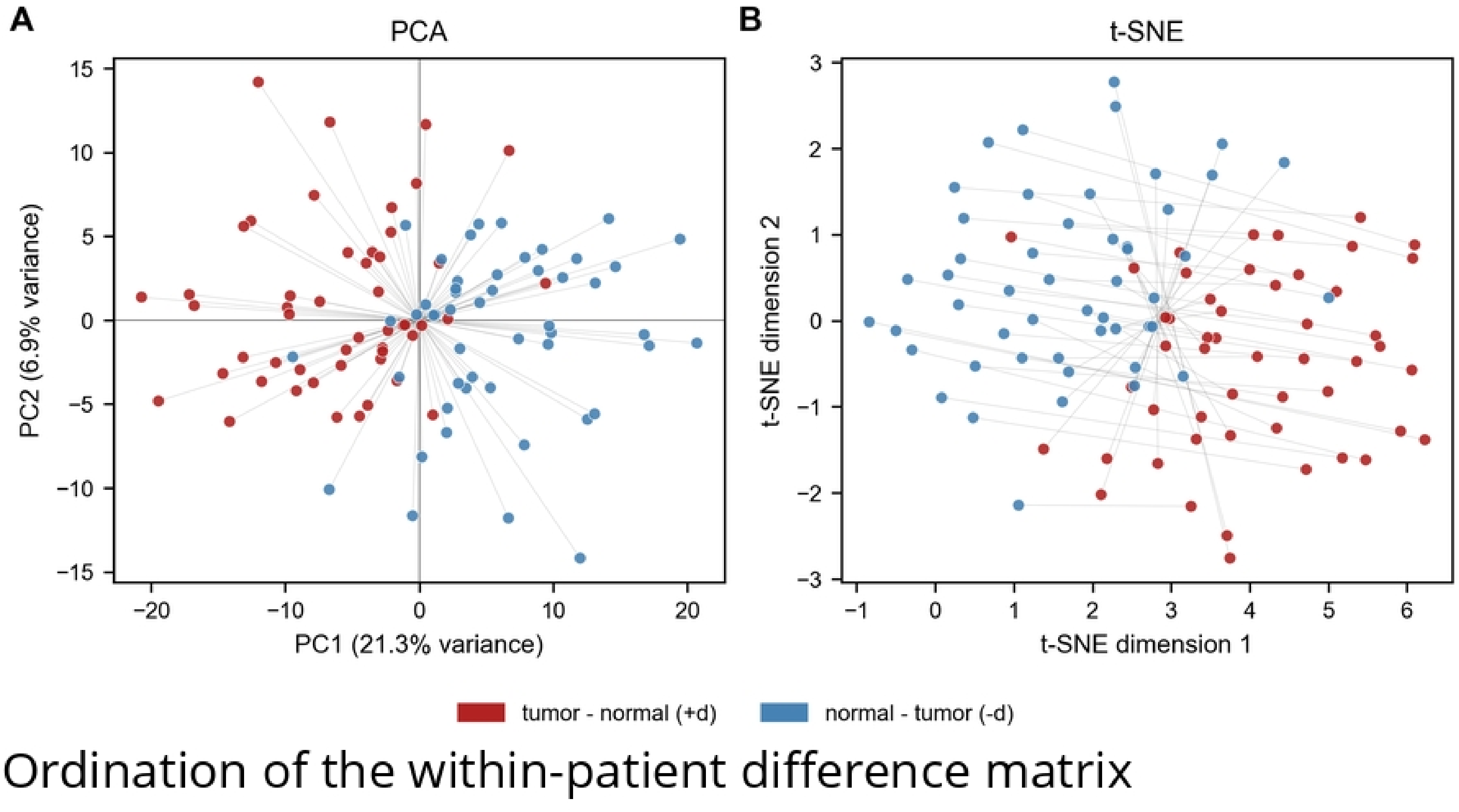
Ordination of the within-patient difference matrix. The *±d* matrix used to train the paired classifier, ordinated by PCA (A) and t-SNE (B). Red points are tumor-minus-normal differences (+*d*) and blue points are their mirrored counterparts (*−d*); gray lines join each patient’s two rows. Separation along PC1 indicates a shared direction of tumor-associated change.

### Taxa driving the paired classifier

The 20 most important taxa for the paired classifier are shown in Fig 6 and listed with their direction and effect size in Table 2. All 20 remained significant after Benjamini–Hochberg correction across the 134 genera tested (largest *q* = 0.041), as did 55 of the 134 genera overall at *q <* 0.05.

**Fig 6.**
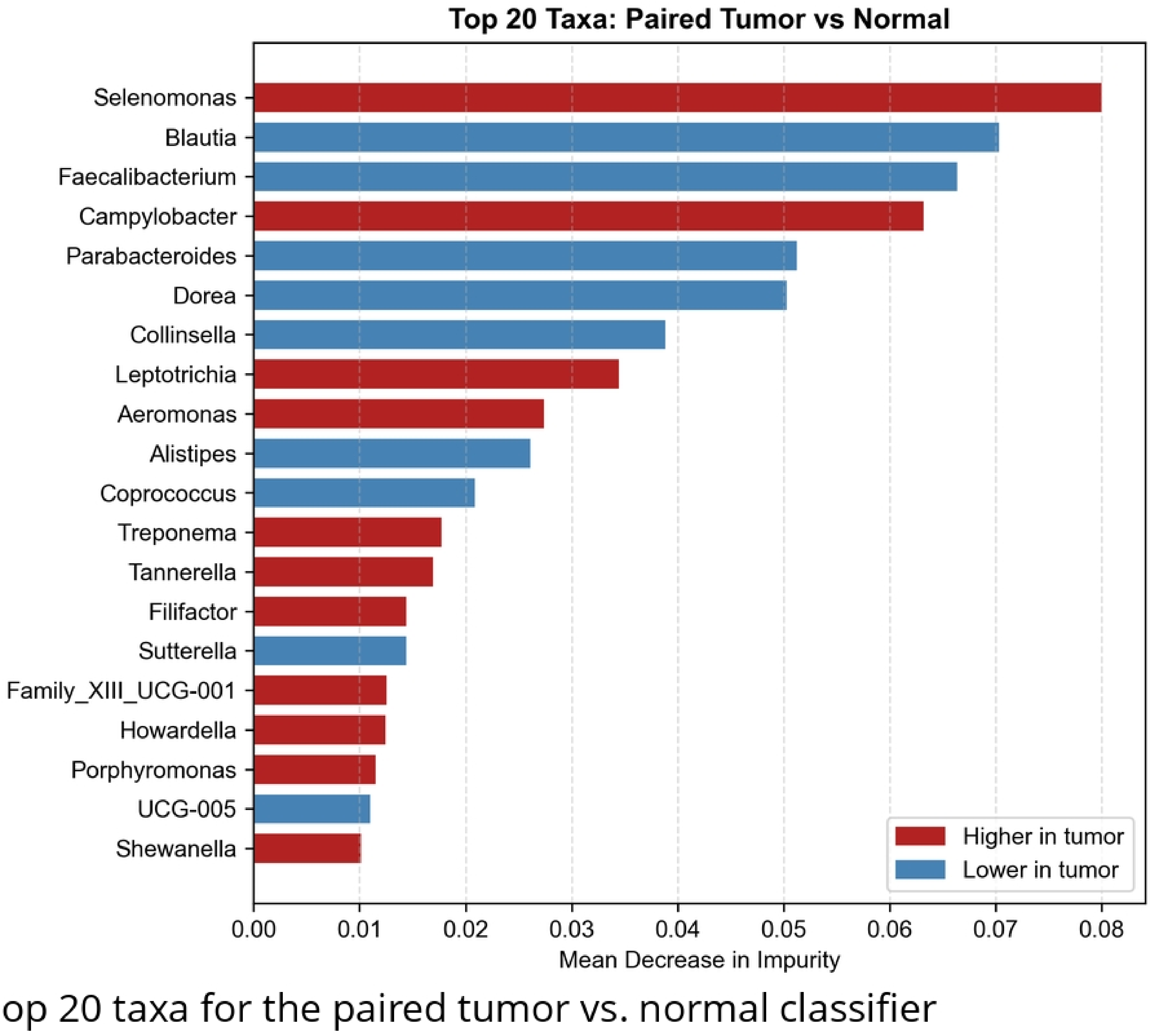
Top 20 taxa for the paired tumor vs. normal classifier. Importance is measured by mean decrease in impurity. Bars are colored by the direction of the median within-patient shift: red for genera higher in tumor tissue, blue for genera lower in tumor tissue.

**Table 2.** Top 20 taxa for the paired tumor vs. normal classifier.

| **Genus** | **Importance** | **Median** *d* | *q* **(BH)** |
|---|---|---|---|
| *Selenomonas* | 0.080 | +0.92 | < 0.0001 |
| *Blautia* | 0.070 | −1.49 | < 0.0001 |
| *Faecalibacterium* | 0.066 | −1.43 | < 0.0001 |
| *Campylobacter* | 0.063 | +1.03 | < 0.0001 |
| *Parabacteroides* | 0.051 | −1.57 | < 0.0001 |
| *Dorea* | 0.050 | −1.37 | < 0.0001 |
| *Collinsella* | 0.039 | −0.88 | 0.0004 |
| *Leptotrichia* | 0.035 | +0.35 | < 0.0001 |
| *Aeromonas* | 0.028 | +0.38 | 0.0005 |
| *Alistipes* | 0.026 | −0.91 | 0.0004 |
| *Coprococcus* | 0.021 | −0.63 | 0.0032 |
| *Treponema* | 0.018 | +0.42 | 0.0003 |
| *Tannerella* | 0.017 | +0.24 | 0.0012 |
| *Filifactor* | 0.015 | +0.24 | 0.0066 |
| *Sutterella* | 0.015 | −0.52 | 0.0061 |
| Family_XIII_UCG-001 | 0.013 | +0.32 | 0.0043 |
| *Howardella* | 0.013 | +0.28 | 0.0031 |
| *Porphyromonas* | 0.012 | +0.23 | 0.0317 |
| UCG-005 | 0.011 | −0.05 | 0.0414 |
| *Shewanella* | 0.010 | +0.33 | 0.0043 |

Importance is mean decrease in impurity. Median *d* is the median within-patient difference (tumor minus normal) on the CLR scale; positive values indicate enrichment in tumor tissue. *q* is the Wilcoxon signed-rank *p*-value adjusted with the Benjamini–Hochberg procedure across all 134 genera.

### Recurrence was not predictable under either design

Applying the same two designs to recurrence produced no signal above chance. The unpaired recurrence RFC reached a mean AUC of 0.637 *±* 0.145 over 20 repeats of patient-grouped 5-fold CV; under a patient-level label permutation, an observed AUC of 0.604 sat inside a null centered at 0.508 (*p* = 0.16). The paired recurrence RFC, trained on the 50 within-patient difference vectors, reached a mean AUC of 0.546 *±* 0.173 and a balanced accuracy of 0.511 *±* 0.117 over 20 repeats of 5-fold CV; its permutation test gave an observed AUC of 0.663 against a null mean of 0.503 (*p* = 0.10, Fig 7). Results are summarized in Table 3.

**Fig 7.**
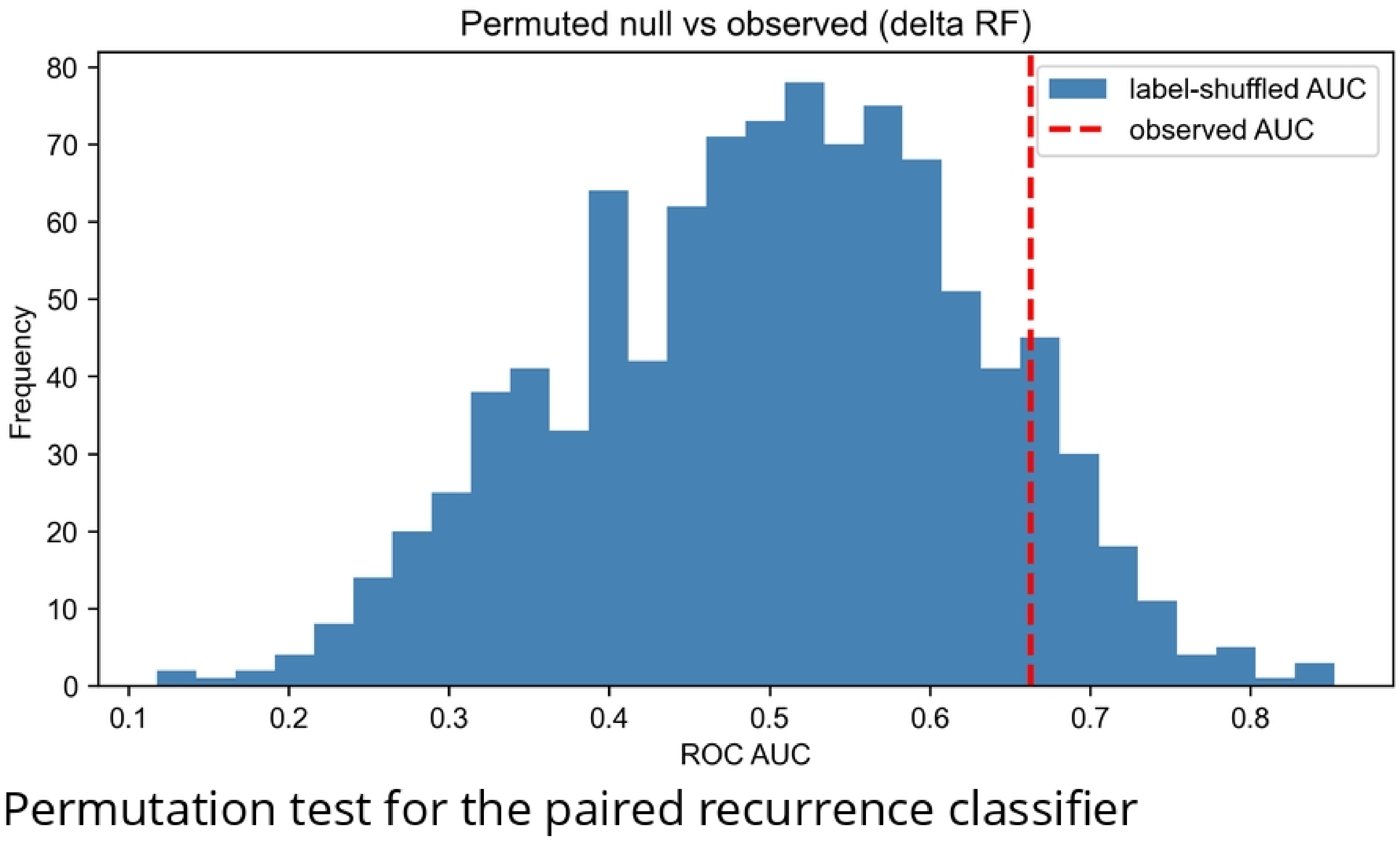
Permutation test for the paired recurrence classifier. Unlike the tumor vs. normal classifiers, the observed AUC (red) falls within the null distribution (*p* = 0.10).

**Table 3.** Recurrence classifier performance.

|  | **Unpaired** | **Paired** |
|---|---|---|
| Rows | 101 samples | 50 patients |
| Mean ROC AUC | 0.637 ± 0.145 | 0.546 ± 0.173 |
| Balanced accuracy | — | 0.511 ± 0.117 |
| Permutation AUC | 0.604 | 0.663 |
| Null mean AUC | 0.508 | 0.503 |
| *p* | 0.16 | 0.10 |

## Discussion

The pairing behavior observed in the t-SNE and the low *p*-value for randomized pairs establish that the inter-individual signal in this cohort is stronger than that of tissue type. The classifiers quantify the Importance is mean decrease in impurity. Median *d* is the median within-patient difference (tumor minus normal) on the CLR scale; positive values indicate enrichment in tumor tissue. *q* is the Wilcoxon signed-rank *p*-value adjusted with the Benjamini–Hochberg procedure across all 134 genera.

Mean ROC AUC and balanced accuracy are given as mean and standard deviation across 100 folds (20 repeats of 5-fold CV). The unpaired design used patient-grouped folds; the paired design has one row per patient and needs no grouping. Neither result is significant. implication of this observation in the context of classification of normal and tumor samples. An RFC trained on individual biopsies could separate tumor from normal tissue, but only at an AUC of 0.75, misclassifying roughly a third of samples despite the two tissue types differing in the most direct way available in this dataset. Referencing each patient’s tumor against their own normal tissue, which removes that patient’s microbiome baseline by construction, raised performance to an AUC of 0.91 and identified the correct tumor sample for 82% of patients. The tumor-associated signal is therefore present and reasonably consistent across patients; pooling samples across individuals is what obscures it.

The ordination of within-patient differences shows why. PC1 of the difference matrix explains 21.3% of variance, nearly double the 11.7% of PC1 in the pooled sample data, and the direction labels separate along it even though the ordination is unsupervised and the matrix is centered at the origin by construction. This is the geometric statement of the same result: once each patient’s baseline is subtracted, what remains is dominated by a single shared axis of tumor-associated change. In the pooled data that axis is a minor component competing with inter-individual variation for the leading principal components.

The taxa driving the paired classifier fall into two groups, and the paired design is what makes the direction interpretable, since each taxon’s shift is measured within a patient rather than across a heterogeneous cohort. The first group is oral and periodontal genera enriched in tumor tissue: *Selenomonas*, *Campylobacter*, *Leptotrichia*, *Treponema*, *Tannerella*, *Porphyromonas*, and *Filifactor*. Oral-derived bacteria are recurrently enriched in CRC stool and tissue [18–20], and oral microbes have been found to be both significantly enriched and highly ranked as random forest features in CRC [21].

The second group is gut commensals depleted in tumor tissue, including the butyrate producers *Faecalibacterium*, *Blautia*, *Dorea*, and *Coprococcus*, along with *Parabacteroides*, *Alistipes*, *Sutterella*, and *Collinsella*. Low butyrate producers are consistently associated with CRC [22], *Roseburia* and *Flavonifractor* have been linked to recurrence-free survival [23], and *Collinsella* has been reported to be higher in healthy controls than in CRC patients [24]. The depletions carried the largest effect sizes in the cohort, up to 1.57 CLR units for *Parabacteroides*, suggesting that loss of commensal taxa is at least as prominent a feature of the tumor-associated shift as gain of oral pathobionts.

Recurrence, by contrast, could not be predicted from either unpaired profiles or within-patient differences. Several factors plausibly contribute. The cohort contains only 17 recurrent patients among the 50 pairs, which sharply limits power; recurrence depends heavily on clinical variables such as stage and treatment that were not modeled here; and any microbial recurrence signal may simply be weaker than the variation that remains even after pairing. The unpaired design scored somewhat higher than the paired one (AUC 0.637 vs. 0.546), which may suggest that whatever recurrence-related information exists resides in a patient’s overall microbiome rather than in the tumor-specific shift, but neither result was significant and this ordering should not be over-read.

Overall, the large gain from pairing in the tumor vs. normal task, together with the similarity permutation test, indicates that cross-individual comparisons are underpowered relative to within-individual designs. Individuals’ microbiomes differ enough that a real and biologically coherent tumor-associated signal is masked when samples are pooled. This emphasizes the importance of carefully designed studies in which multiple samples are taken from each individual, and of validation schemes that respect that structure.

Limitations of this study include the modest cohort size, a single study population drawn from one medical center, genus-level 16S rRNA resolution, and the absence of clinical covariates. The paired design also measures only the difference between two tissue sites at one time point, and cannot distinguish tumor-driven changes from pre-existing site-specific variation. In the future, a similar approach should be applied to longitudinal data, so that interpersonal signals can be assessed for similarity over time rather than across tissue location. Additionally, it is interesting to note that some of the samples on the t-SNE are not near each other, and further investigation into why some patients have higher microbiome similarity between their own samples than others may be warranted.

## Supporting information

**S1 Table. Sequence length statistics**. Summary of ASV sequence lengths after QIIME 2 processing.

**S2 Table. Feature frequency per sample**. Summary of feature counts per sample after QIIME 2 processing.

